# The skin is a rapid and specific microbial sensor in the squid-vibrio symbiosis

**DOI:** 10.64898/2026.12.10.773064

**Authors:** Vera Beilinson, Drew D. Honson, Alexis C. Hargadon, Nicolina G. Ranieri, Brandon Jatico, Lior Pachter, Edward G. Ruby, Margaret J. McFall-Ngai

## Abstract

The surface of the skin is where many animals first encounter microbes after birth or hatching and often serves as a critical microbial sensor, directing changes in animal biology to prepare for future microbial encounters. Here, we observe microbe-specific skin responses during the earliest interactions between the Hawaiian bobtail squid (*Euprymna scolopes*) and its luminous bacterial symbiont (*Vibrio fischeri*). We show that, within minutes of exposure, ciliary tuft cells in the squid skin bind *V. fischeri* cells present in the ambient water. Detection of *V. fischeri* leads to a rapid but transient downregulation of genes encoding antimicrobials in the skin. Transcriptional changes in the skin are accompanied by gene expression changes in the light organ. None of these changes occur when juveniles are in seawater that contains a typical complex marine microbial community but lacks the squid symbiont. Together, these results provide evidence that the skin is a highly sensitive and specific sensor of *V. fischeri* that signals the light organ to prepare for colonization.

## INTRODUCTION

At birth, animals enter a world teeming with environmental microbes. In animals that undergo sterile development, i.e., all known vertebrates and many invertebrates, an immediate challenge upon entering that world is distinguishing future members of its mutualistic microbiome from potential pathogens. Many animals first encounter microbes on the surface of their largest organ, the skin. In mammals, the skin microbiome directly trains and modulates the immune system, systematically affecting the host (*1, 2*). While the skin microbiome has been characterized extensively, particularly in mammals, whether the skin is involved in microbiome recognition during the initial seconds to minutes of contact has not been robustly studied (*3*).

The squid-vibrio symbiosis presents an experimentally accessible opportunity for examining these earliest stages of host-microbe communication. The Hawaiian bobtail squid, *Euprymna scolopes*, is born sterile with an uncolonized light-emitting organ that acquires its sole symbiont species, the luminous bacterium *Vibrio fischeri*, from seawater within hours after hatching (*4*). After colonizing this organ, the symbionts produce light that camouflages the squid through counterillumination (*5*). In the laboratory, squid can be hatched into natural seawater containing a large consortium (∼10^6^ microbes/mL) of marine microbes that lacks the symbiont. Addition of *V. fischeri* to this seawater allows the temporal sequence of symbiotic events to be precisely measured. Previous research took advantage of this distinctive approach to uncover the earliest point after exposure (∼3 h) at which 1-10 *V. fischeri* cells can be found as aggregates on the surface of the squid nascent light organ (Fig. 1A) (*6*). The delay between hatching and binding of *V. fischeri* to the light-organ surface is largely due to anatomy. The mantle cavity of hatchling *E. scolopes* contains only ∼1 µl of seawater, so the light organ is exposed to < 1,000 microbes at any given time (*7*). Intriguingly, some processes associated with *V. fischeri* recognition precede the symbiont binding to this surface. For example, hemocytes, the squid immune cells, traffic into the light organ within 2 h of symbiont exposure, and light-organ mucus shedding increases 1 h after exposure (*6, 8, 9*). Even more remarkably, ciliary beat frequency on the light-organ surface increases a mere 5 min after exposure, a time by which fluid mechanics considerations suggest no bacteria have yet directly interacted with the light organ (*4, 7*). Taken together, these phenomena indicate that sensory features of the host other than the light organ itself rapidly detect symbionts and communicate this message to the light organ, priming it for colonization.

**Figure 1.**
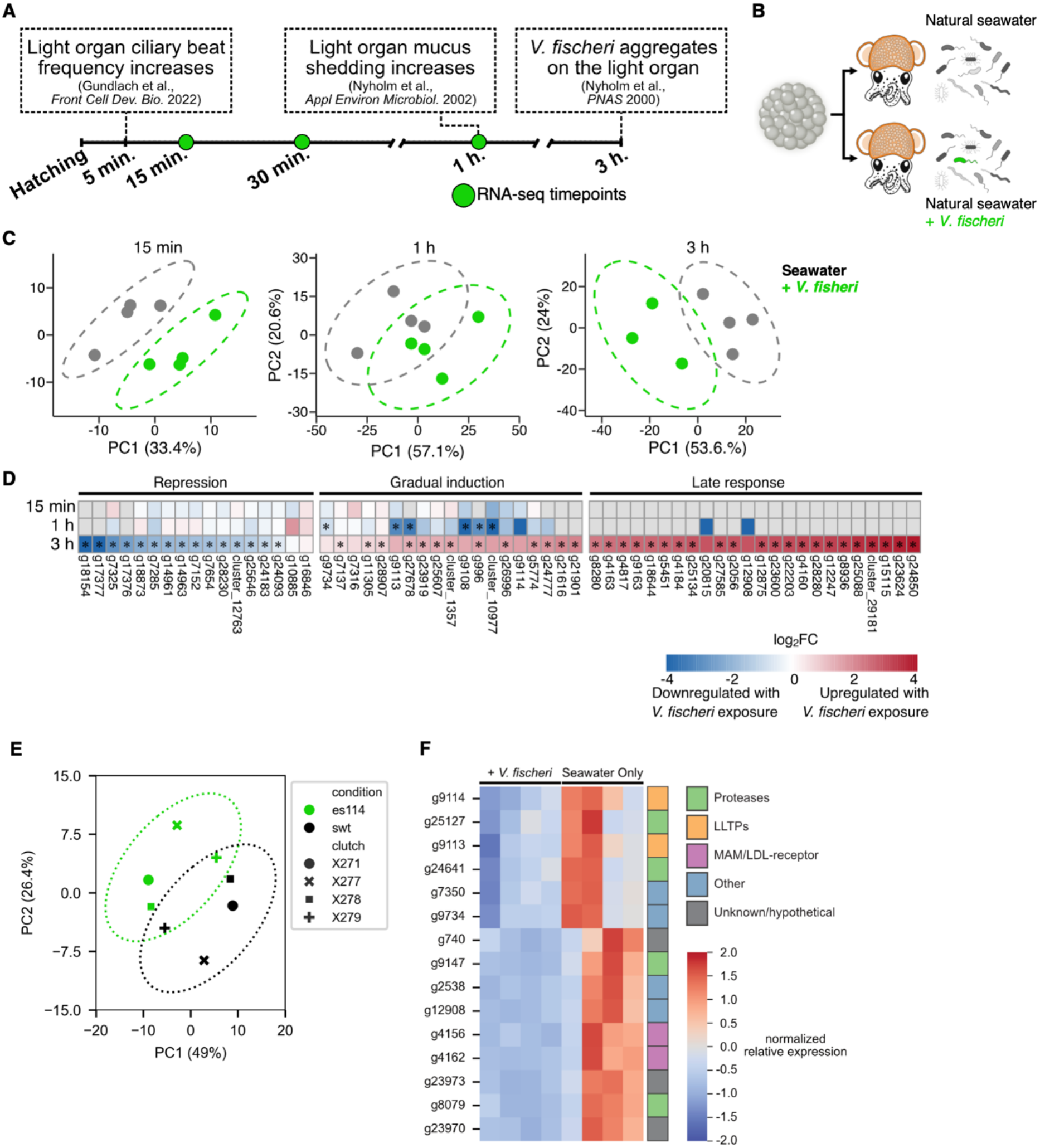
The skin of the Hawaiian bobtail squid exhibits a rapid transcriptional response to *V. fischeri* exposure. (**A**) Timeline of early events in the squid-vibrio symbiosis and RNA-seq timepoints. Note that 15 min and 1 h timepoints precede contact of *V. fischeri* with the light organ. (**B**) Schematic of the two RNA-seq conditions in this study. Both contain a complex consortium of marine microbes, so phenotypes characteristic of the +*V. fischeri* condition have some specificity to the light organ symbiont. (**C**) PCA of skin RNA-seq at 15 min, 1 h, and 3 h showing symbiosis-dependent transcriptional differences even at the earliest time point. (D) Differential gene expression patterns identified in the skin (+*V. fischeri* / seawater control). The repression cluster contains genes that gradually lose relative expression over 3 h of exposure. The gradual induction cluster contains genes that gradually gain relative expression over 3 h. The late response genes are largely undetectable in the +*V. fischeri* condition at 15 min and 1h but have dramatically higher expression than seawater controls 3 h after exposure to *V. fischeri*. (**E)** PCA of light organ RNA-seq at 1 h post-exposure to *V. fischeri*. Ellipses represent 90% confidence intervals. (**F**) DEGs identified in the light organ 1 h post-exposure to *V. fischeri*.

In this work, we demonstrate that the skin of the host squid rapidly and specifically detects *V. fischeri* against a diverse background of other marine microbes present in natural seawater. We identify significant transcriptional changes that occur in the skin within 1 h of *V. fischeri* exposure and show that ciliary tuft cells on the skin surface bind *V. fischeri* within minutes of exposure. Our results suggest that the skin of *E. scolopes* has a brief window after hatching during which *V. fischeri* can associate with cells on the skin surface. After this period, the skin becomes strongly antimicrobial such that in later stages of growth the squid surface epithelium is maintained largely sterile (*10*). Together, these results reveal the skin to be an acutely sensitive microbial sensor with the potential to transmit the earliest symbiotic signals throughout the body of the host in preparation for efficient colonization of the light organ.

## RESULTS

### Gene expression in the squid skin rapidly and specifically responds to *V. fischeri* cells

To evaluate whether the skin transcriptionally responds to *V. fischeri*, we performed RNA-seq on mantle skin collected at 15 min, 1 h, and 3 h following exposure to natural seawater either with or without *V. fischeri* present (Fig. 1, A and B). In treatments with *V. fischeri*, the bacteria were added to natural seawater at 5000 CFUs/mL, ∼0.5% of the typical 10^6^ microbes/mL in seawater (*11*). Already at the 15 min timepoint, principal component analysis (PCA) showed distinct transcriptional responses to *V. fischeri* that were not induced in the presence of the other members of the seawater microbial assemblage (Fig. 1C). Modeling suggests that at 1000 CFUs per mL, between 1 and 118 *V. fischeri* cells contact the skin within the first 15 min of exposure (fig. S1A). This finding implies that the skin is highly sensitive to the microbe’s presence. The number of significantly differentially expressed genes (DEGs) in the skin increased at 1 h and was highest at the 3 h timepoint, coinciding with the arrival of bacteria at the light organ (Fig. 1C, fig. S1B).

We identified three major temporal expression patterns across the DEGs, defined as genes that change two-fold or greater relative to the seawater-only control at one or more timepoints, in the skin: (i) a repression cluster – genes whose expression progressively decreased relative to unexposed skin at 3 h; (*12*) a gradual-induction cluster – genes that gradually increased expression relative to unexposed across the time course; and (iii) a late-response cluster – genes that were unchanged by 1 h, but strongly induced at 3 h when bacteria first contact the light organ (Fig. 1D). The repression cluster comprised genes associated with oxidative stress, innate immunity, and catabolism such as hemocyanin, which has dual roles in oxygen transport and antimicrobial activity, and superoxide dismutase (data S1) (*13*). The gradual induction cluster was enriched for genes associated with extracellular adhesion, lipid-associated signaling, and epithelial interface organization. The late-response cluster was characterized by genes involved in plasma membrane and extracellular matrix (ECM) remodeling factors. These included ECM structural components such as collagen and agrin, proteases such as cathepsin L, hepsin, and chymotrypsin, and proteins involved in cholesterol transport, reception, and chemical modification. Thus, the RNA-seq analysis showed that the skin rapidly and specifically responds to the presence of *V. fischeri* prior to any interaction of future symbionts with the light organ.

### The light organ transcriptionally responds to *V. fischeri* exposure before the bacteria contact the organ surface

To assess whether light-organ gene expression changes as the skin senses *V. fischeri*, we performed RNA-seq on the light organ at 1 h post-exposure to seawater either with or without *V. fischeri*. Notably, this timepoint is earlier than any previous sampling and precedes any direct contact between future symbionts and the light organ (*6, 8, 14*). PCA analysis showed that, as with the skin, the light organ adopts a distinct gene expression pattern 1 h after the animal is exposed to *V. fischeri* (Fig. 1C). We observed that this pattern is defined by a small number of significantly downregulated genes (Fig. 1D, data S2). Many of the DEGs in the light organ were the same as those differentially regulated in the skin. Large lipid transfer proteins (LLTPs) were downregulated in both the skin and light organ 1 h post-exposure. In contrast, chymotrypsin and several cathepsins were repressed in the light organ at 1 h, while in the skin these genes were largely undetectable at both 15 min and 1 h, but strongly induced at 3 h. These results show that the light organ has not only physiological responses that anticipate colonization, but also transcriptional responses.

### Exposure to *V. fischeri* upregulates chitin-binding and mucin genes in ovate cells of the skin

Many of the genes most strongly differentially regulated at 3 h post-exposure were related to ECM structure and cell-cell adhesion, glycoproteins including several mucin-like genes, and genes involved in plasma membrane composition (Fig. 2A, data S3). To functionally interrogate these factors, we focused on two genes induced by *V. fischeri* at 3 h: a mucin-like protein (g24850) and a chitin-binding protein (g23624) (Fig. 2B). We performed hybridization chain reaction (HCR) to identify the skin cell types that express these genes. Transcripts were found near the epidermal surface in comma-shaped clusters morphologically similar to mucus-secreting ovate cells (Fig. 2C and D) (*15*). Transcript clusters were more abundant in *V. fischeri*-exposed animals, consistent with our transcriptomic analysis (Fig. 2E). Although RNA-seq did not show upregulation earlier than 3 h, HCR revealed that secretory cells expressing mucin-like and chitin-binding proteins are visible 15 min post-exposure (Fig. 2F). This finding suggests that *V. fischeri* induced transcriptional responses may occur earlier than bulk transcriptomics can detect if they initially occur in a small number of cells. In natural seawater lacking *V. fischeri,* some ovate cells express mucin-like and chitin-binding proteins; however, induction of expression is weak and by 3 h appears lower than at 0 h (Fig. 2A and F). These results suggest that *V. fischeri* detection drives a gradual and perhaps localized increase in skin mucus production, or at least the prerequisite transcriptional changes to allow mucus production at a later stage.

**Figure 2.**
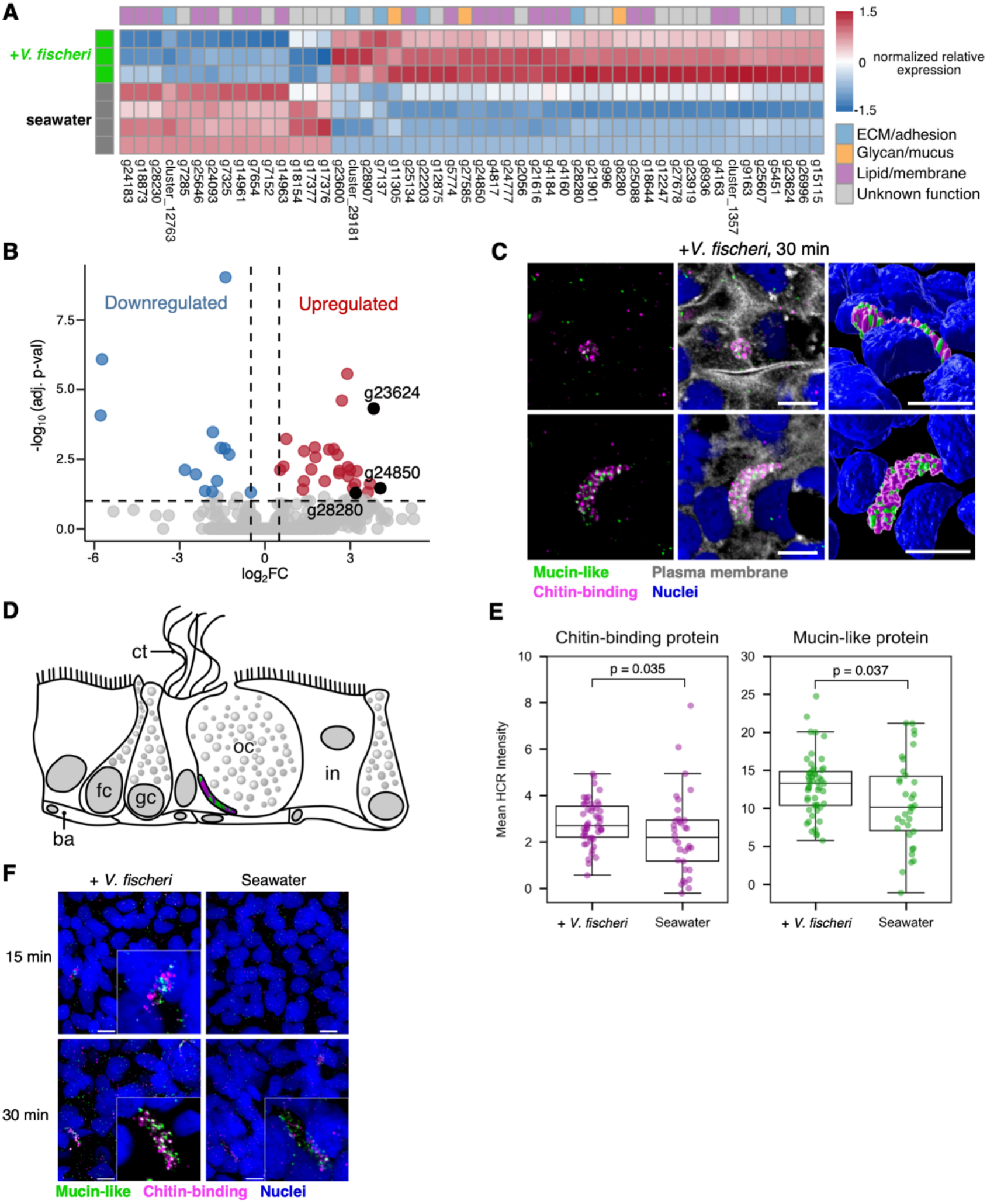
Ovate cells express a mucin-like protein and a chitin-binding protein after symbiont exposure. (**A**) DESeq2 normalized gene expression 3 h post-exposure to seawater with or without *V. fischeri*. Differentially expressed genes were enriched for ECM components, lipid modifying enzymes and transporters, and glycoproteins such as mucins. (**B**) Volcano plot highlighting a mucin-like protein (g24850), a chitin-binding protein (g23624), and collagen alpha-1 (XII) (g28280). (**C**) HCR showing comma-shaped cells expressing mucin-like and chitin-binding proteins 30 min after *V. fischeri* exposure. (**D**) Schematic of skin types in the skin. Green and purple indicate the cell bodies of ovate cells that are morphologically similar to the “commas” seen in HCR. (ct = ciliary tuft cell, fc = flask cell, go = goblet cell, oc = ovate cell, in = interstitial cell, ba = basal epithelial cell) (**E-F**) Quantification (E) of 15 min HCR images as seen in (F). P-values derived from the two-sided Mann-Whitney U test. Mucin-like and chitin-binding clusters were more abundant and had stronger HCR signal in symbiotic animals. (*6*) Mucin-like and chitin-binding protein HCR in seawater with and without *V. fischeri*. *V. fischeri* induced faster and stronger induction of gene expression.

### *V. fischeri* drives rapid repression of an antimicrobial gene family in skin ciliary tuft cells

Among the most strongly repressed transcripts 1 h after exposure was a family of large lipid transfer proteins (LLTPs) structurally characterized by von Willebrand domains, vitellogenin N-terminus-like domains, and lipovitellin superhelices (Fig. 3A, fig. S2A). Beyond their function in lipid transfer, many LLTPs have antimicrobial properties (*16*). Four of these transcripts (g9108, g9113, g9114, and cluster_10977) reduce expression between 15 min and 1 h of *V. fischeri* exposure and return to near baseline expression by 3 h (Fig. 3B), a time when *V. fischeri* has already been selected on the light-organ surface. Interestingly, the light organ appears to show the opposite pattern, inducing LLTP genes at 3 h and either maintaining that expression level or returning to baseline by 24 h (fig. S2B) (*8, 14*).

**Figure 3.**
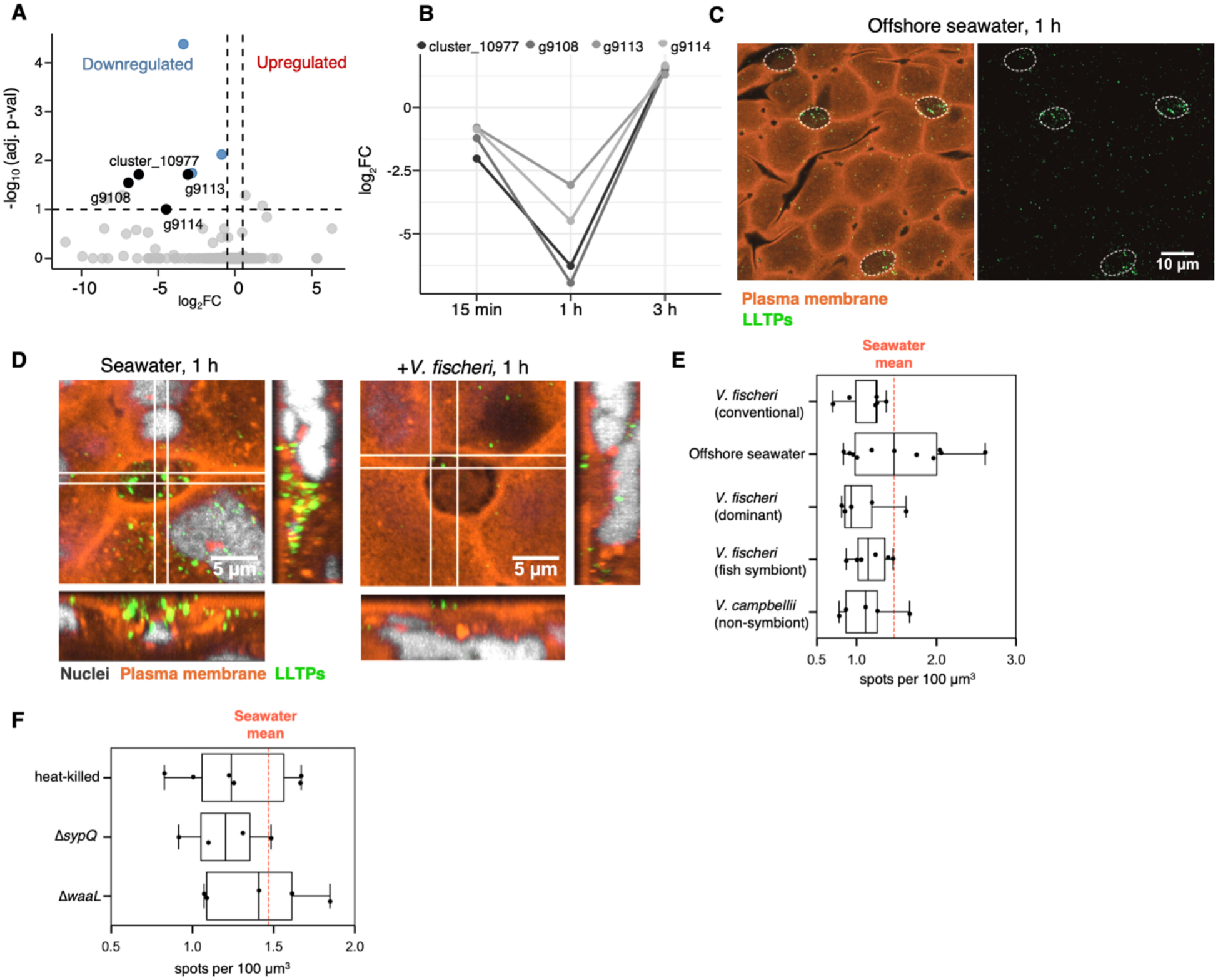
The *V. fischeri* O-antigen drives repression of LLTP genes in the skin. **(A)** Volcano plot of differential gene expression at 1 h post-exposure. Labeled genes are predicted LLTPs. (**B**) Expression patterns of LLTP genes labeled in (A). All show repression relative to seawater controls at 1 h followed by mild activation at 3 h. (**C**) HCR of LLTP genes in non-symbiotic skin showing robust expression concentrated in ciliary tuft cells. (**D**) Magnified HCR of LLTPs in non-symbiotic and symbiotic skin showing loss of expression in ciliary tuft cells 1 h post-exposure. (**E**) Quantification of LLTP HCR z-stacks in skin of animals colonized with different strains of *V. fischeri* and the non-symbiotic *Vibrio campbellii*. All strains showed LLTP repression relative to non-symbiotic animals, but a dominant colonizing *V. fischeri* strain (MB13B2) showed slightly stronger repression than the conventional laboratory strain (ES114). (**F**) Quantification of HCR z-stacks from heat-killed and mutant *V. fischeri* strains. The O-antigen ligase (*waaL*) mutant showed no loss of expression relative to non-symbiotic animals, the only condition tested that showed this phenotype.

To examine the localization of LLTP transcripts within the tissue, we performed hybridization chain reaction fluorescence *in situ* hybridization (HCR-FISH) using a pool of probes against the differentially regulated LLTP genes. Confocal microscopy revealed that although LLTPs are expressed across the skin surface layer, they are most concentrated in ciliary tuft cells (Fig. 3C, fig. S2C). As predicted by RNA-seq, 1 h exposure to *V. fischeri* caused a loss of LLTP expression relative to the control seawater treatment (Fig. 3D and E). To determine whether LLTP family downregulation was specific to squid symbionts, we measured their expression in ciliary tuft cells of animals exposed to a dominant strain (*V. fischeri* MB13B2, which forms larger light-organ aggregates and colonizes more rapidly than the conventional laboratory strain, ES114), a Japanese pinecone fish symbiont (*V. fischeri* MJ11), and a non-symbiotic *Vibrio* species, *V. campbellii* (alternatively classified as *V. harveyi*) strain KNH1 (*6, 17–20*). All conditions showed LLTP repression relative to untreated controls (Fig. 3E).

To determine whether active bacterial processes such as motility or outer membrane vesicle (OMV) production were required for LLTP downregulation, we performed HCR on squid exposed to heat-killed *V. fischeri* cells (Fig. 3F). Exposure to heat-killed *V. fischeri* induced similar levels of LLTP repression as live bacteria, albeit with a greater degree of variation. We next measured the effect of bacterial surface factors on LLTP expression by exposing squid to *V. fischeri* ES114 deletion mutants in either the exopolysaccharide exporter *sypQ* or the LPS O-antigen ligase *waaL* (*21, 22*). Exposure to Δ*sypQ* repressed LLTPs at a level similar to wild-type; in contrast, Δ*waaL* showed LLTP levels closer to offshore seawater than to wild-type but did not differ significantly from either. (Fig. 2F). As such, the O-antigen may be one microbial signal required for inducing a full LLTP downregulation response in ciliary tuft cells, but substantial experimental variability makes this mechanism difficult to confirm.

### *V. fischeri* binds to ciliary tuft cells in the skin

To investigate the physiology of how the skin detects *V. fischeri*, we performed live imaging of *E. scolopes* during the initial minutes of exposure to these bacteria. Anesthetized squid were labeled with Cell Mask Orange, exposed to GFP-labelled *V. fischeri*, and observed using confocal microscopy. Within 3-5 min of exposure, *V. fischeri* ES114, the conventional laboratory strain, aggregated on the ciliary cells of the skin (Fig. 4A, Movie S1 and 2). Although some *V. fischeri* occasionally interacted with other interstitial epithelial cells, the bacteria were largely concentrated around the cilia (fig. S2C). Addition of a dominant, hyper-aggregation strain (MB13B2) showed substantially larger aggregates at skin ciliary cells, similar to the aggregates observed on the light-organ surface (Fig. 4B, Movie S3 and 4) (*17*). To visualize the *V. fischeri* aggregates with higher resolution, we performed HCR for 16S rRNA on fixed tissue (Fig. 4C). Consistent with the live imaging, HCR revealed that the conventional laboratory strain of *V. fischeri* aggregated on ciliary cells. This observation suggests that the ciliary cells, where LLTP antimicrobial expression is transiently repressed during the first hour of exposure, are the primary interaction site between the skin and *V. fischeri*.

**Figure 4.**
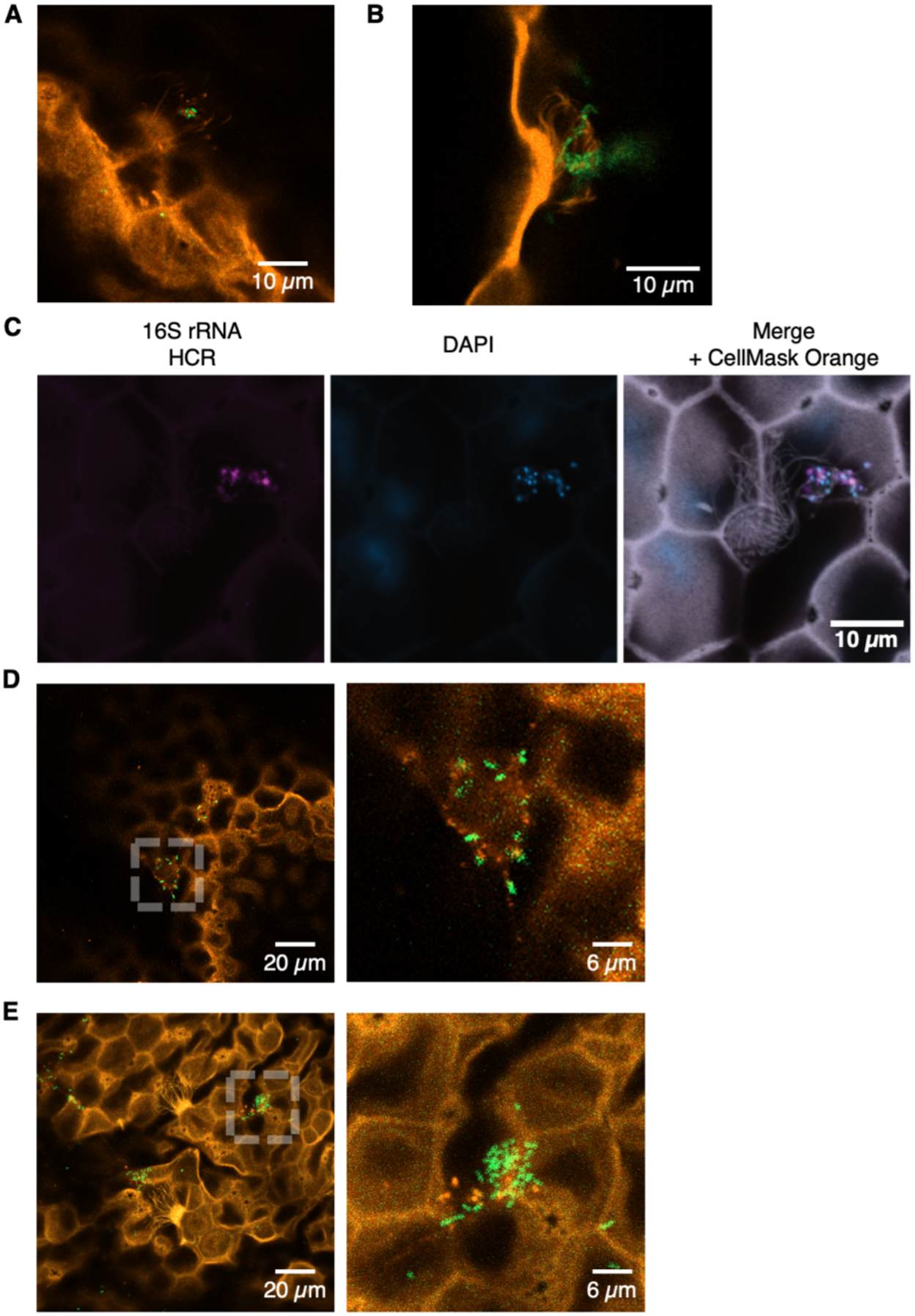
*V. fischeri* aggregates on ciliary cells on the skin surface. (**A**) Conventional laboratory strain of *V. fischeri* expressing GFP (green) bound to ciliary tuft cells labeled in CellMask Orange (orange). Images taken 3-5 min post-exposure to newly hatched squid. See also Movies S1 and S2. (**B**) Dominant strain of *V. fischeri* expressing GFP (green) bound to ciliary tuft cells labeled in CellMask Orange (orange). Images taken 3-5 min post-exposure to newly hatched squid. See also Movies S3 and S4. **(C)** HCR of 16S rRNA showing the conventional laboratory strain of *V. fischeri* bound to ciliary cells. (**D-E**) Conventional laboratory strain of *V. fischeri* expressing GFP (green) caught in secretory material on the skin surface (CellMask Orange, orange). Squid were colonized with *V. fischeri* for 24 h, then re-inoculated with fresh *V. fischeri* culture.

We performed live imaging 24 h after colonization to see whether *V. fischeri* cells remain bound to cilia over longer periods of time (Movie S5 and S6). Consistent with a previous report, we observed no bacteria on the ciliary cells or elsewhere on the skin at the 24 h timepoint (*10*). When squid were exposed to GFP-labeled *V. fischeri* after 24 h, they did not associate with ciliary cells but, instead, became trapped in mucus secretions on the skin surface (Fig. 4E-F).

## DISCUSSION

This work’s key findings are that (i) the skin of a marine animal specifically responds to its bacterial symbiont within minutes of exposure, (*12*) the skin detects and binds live *V. fischeri* cells only within the first few hours after hatching, after which the skin becomes sterile, and (iii) the light organ transcriptionally responds to *V. fischeri* during at a time well before the bacteria aggregate on the light-organ surface (Fig. 5).

**Figure 5.**
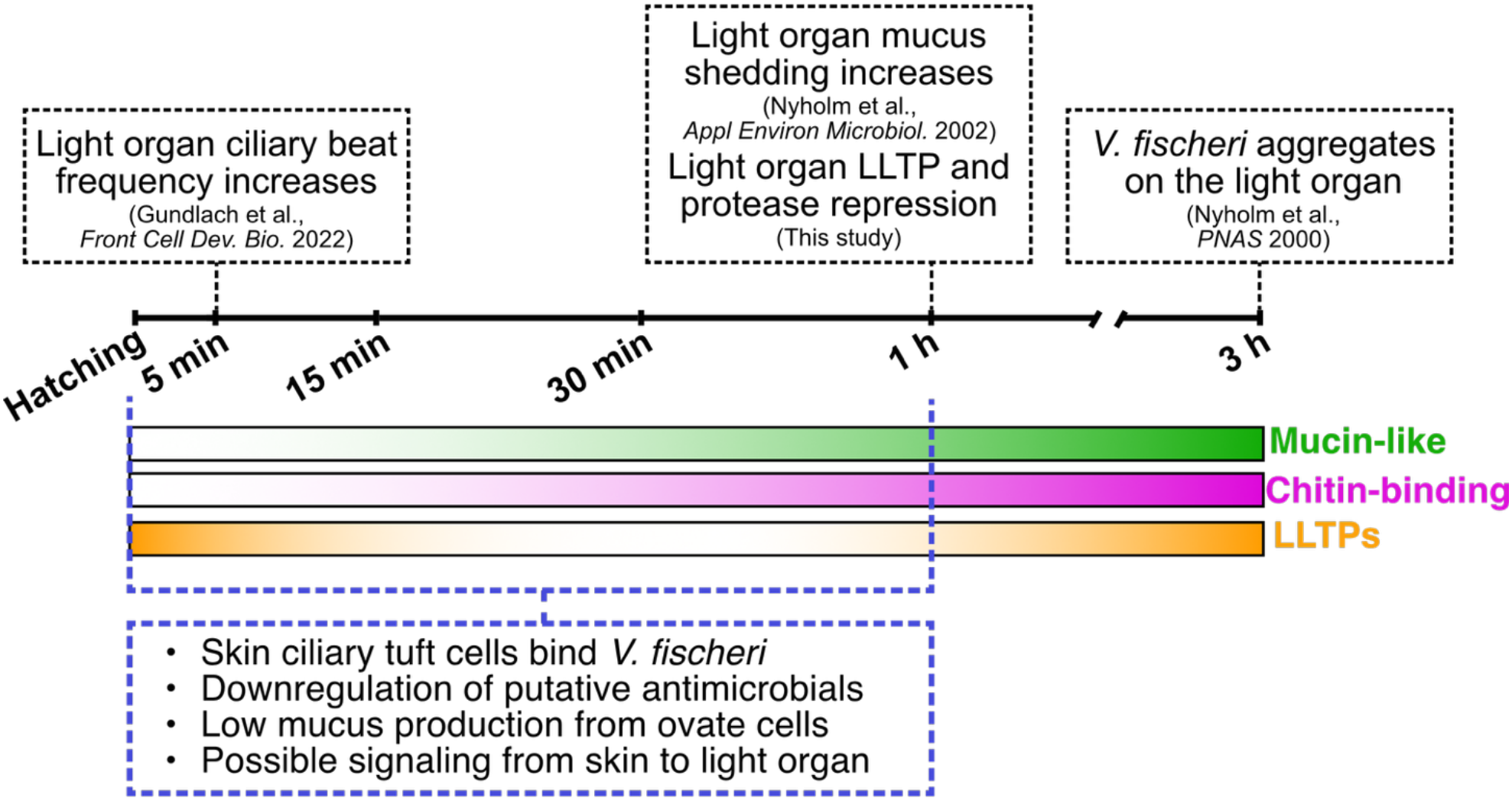
Model for the skin’s role in the squid-vibrio symbiosis. *V. fischeri* cells aggregate on skin ciliary tuft cells in the initial minutes after hatching. Binding leads to transcriptional changes including transient downregulation of putative antimicrobials (LLTPs) and slow induction of mucus production in ovate cells (mucin-like and chitin-binding protein). During this period, the light organ also transcriptionally responds to the presence of *V. fischeri*, despite not interacting with the microbe directly. We suggest that the skin may signal the light organ to prepare for colonization during this period.

The skin of the bobtail squid responds to *V. fischeri* with remarkable speed. Transcriptomic and imaging experiments show differential gene expression within as little as 15 min of exposure to the bacteria, and differences between exposed and unexposed animals become more pronounced in the subsequent 3 h. These transcriptional changes are not a general response to marine microbes or an intrinsic feature of development after hatching. Differential gene expression was measured relative to animals exposed to natural seawater containing ∼10^6^ microbes/mL, but lacking *V. fischeri*. Supplementing the water with 5000 CFU of *V. fischeri* /mL (i.e., ∼0.5% of the total microbial content) was sufficient to drive the observed changes, implying that the response is highly specific.

Exposure to a non-symbiotic *Vibrio* species, *V. campbellii*, recapitulated *V. fischeri-*induced repression of LLTP genes 1 h after hatching, so some cross-detection of closely related *Vibrio* spp. may occur. A possible explanation for cross-detection lies in the finding that LLTP repression is dampened in skin exposed to a Δ*waaL* mutant, which no longer encodes an O-antigen ligase (*22*). The O-antigen of *V. fischeri* is unusual among those of other marine microbes analyzed as it contains the sugar 8-epi-legionaminic acid, making this molecule a compelling candidate for the microbe-associated molecular pattern (MAMP) that allows the skin to distinguish *V. fischeri* from other microbes commonly found in Hawaiian waters (*22*). Although the *V. fischeri* O-antigen is unusual, it is not entirely unique. Derivatives of 8-epi-legionaminic acid have been found in *V. vulnificus* (another *Vibrio* species found in brackish waters in Hawaii), which may explain why the non-symbiotic *V. campbellii*/*harveyi* induced a comparable level of LLTP repression to that of *V. fischeri* (*12*). To more completely explain this phenomenon, the host O-antigen receptor will need to be identified and its affinity to O-antigen variants characterized.

By 24 h after hatching, the skin has become largely sterile and maintains no stable microbiome for the rest of the animal’s life (*10*). To detect *V. fischeri*, however, the skin must have a period after hatching when microbes can more freely associate with the epithelial surface. This period is characterized by low levels of mucin expression in ovate cells, dampened expression of putative antimicrobials such as chitin-binding protein and LLTPs, and association of *V. fischeri* with ciliary tuft cells. By 3 h after hatching, mucin and antimicrobial expression has stabilized at a high level, and by 24 h, *V. fischeri* cells that contact the skin become trapped in the mucus layer, while nearby ciliary cells appear to be free of microbes. A split between permissive and restrictive periods also exists in the light organ. In the first hour after hatching, nonspecific microbes and small (< 2-µm diameter) particles that have entered the light-organ pores can be found in the light-organ crypts, but by two hours they have been expelled and, subsequently, only *V. fischeri* cells can enter (*8*). As yet, the light-organ permissive period has no known function, but the key role of the skin’s initial period of low antimicrobial production may be for the survival and detection of *V. fischeri*.

*V. fischeri* detection by the skin is unlikely to serve a function for the skin itself. The skin is not a symbiotic organ of the Hawaiian bobtail squid; neither *V. fischeri* nor any other microorganisms stably reside on the skin over the animal’s lifetime (*10*). A more likely model is that after the skin detects *V. fischeri*, it signals the light organ to prepare for colonization. Here, we show that the light organ transcriptionally anticipates colonization, downregulating LLTPs, cathepsins, and other genes related to symbiosis establishment at 1 h after the animal is exposed to *V. fischeri*. As no other tissue has yet been shown to respond to *V. fischeri* earlier than the skin, we propose that the skin is likely to be the microbial detector that drives anticipatory changes in the light organ.

If the skin communicates the presence of *V. fischeri* to the light organ, the mechanism of signal transmission remains unclear. One possibility is that ciliary tuft cells have neural connections to the light organ. A recent study thoroughly mapped the organization of neurons in the light organ, finding that the organ is heavily enervated, including in the structures that enable colonization such as the anterior appendages (*23*). The hypothesis that the skin may be communicating with the light organ through neural connections is compelling in part due to the well-documented systemic responses to the skin microbiota in mammals (*1, 2, 24–26*). Langerhans cells present antigens in the manner of other dendritic cells but are also thought to communicate with the peripheral nervous system to coordinate global inflammatory responses (*27*). If ciliary tuft cells communicate in a similar manner, then the squid-vibrio system may offer opportunities to study the role of neural signaling in host-microbe communication.

Other marine animals also face the challenge of selecting horizontally transmitted symbiotic microbes from the broader environmental consortium. The tubeworm *Riftia pachyptila* must acquire its chemoautotrophic partner *Candidatus* Endoriftia from seawater, allowing the microbe to pass through the cytosol of skin cells until it reaches the symbiotic tissue, the trophosome (*28*). Similar processes exist in lucinid clams, bathymodiolin mussels, and beard worms (*28*). Our results suggest that transcriptional analysis of the earliest moments of host-microbe contact in these organisms may illuminate selective mechanisms that are no longer evident at later timepoints.

Evidence exists that, like the bobtail squid, mammals have microbe-specific epithelial responses. For example, colonization of the skin of germ-free mice with the non-pathogenic bacterium *Staphylococcus epidermidis* drives a non-inflammatory immune response that is distinct from the skin’s reaction to pathogens (*2, 25, 29*). Specificity in the skin response to different microbial communities may be relevant to the maturation of the human microbiome, as neonates display different skin microbial communities depending on whether the infant is delivered vaginally or by C-section (*30*). Infants delivered vaginally have a skin microbiome more like that found in the mother’s vagina, while those delivered by C-section adopt microbes from the mother’s skin. The long-term consequences of differences in early skin colonization remain unclear, but the skin’s ability to react differently to different microbial consortia may have implications for neonatal care. Our work underscores the importance of gaining a better understanding of how different microbial consortia initiate distinct immunological and transcriptional programs in clinically relevant contexts.

## MATERIALS AND METHODS

### Animal collection and care

The California Institute of Technology Institutional Animal Care and Use Committee approved all animal protocols and experiments (animal protocol number IA25-1842). Adult *Euprymna scolopes* were collected from Paikō Bay, Oahu, HI, transferred to recirculating tanks at Caltech (Pasadena, CA), and maintained as previously described (*31*). Hatchling squid were used for all experiments. For 15 min, 1 h, and 3 h experiments, only squid that hatched within 5 min of each other were used.

### Bacterial culture and host colonization

Bacterial strains were grown overnight in Luria-Bertani Salt (LBS) medium and subsequently cultured in seawater tryptone (SWT) medium to an OD_600_ of between 0.5-0.8 (*32–34*). Unless otherwise specified, SWT-cultured bacteria were added to offshore seawater from the Scripps Institution of Oceanography, La Jolla, CA. The bacterial inoculum was ∼5,000 CFU/mL for all samples, except the 3 h RNA-seq samples were inoculated at ∼10,000 CFU/mL. Control treatments without a *V. fischeri* inoculum received an equivalent volume of sterile SWT added to the seawater. At the time point of interest, squid were fixed either in RNAlater or in 4% paraformaldehyde (PFA) in marine phosphate-buffered saline (mPBS), which consisted of 450 mM sodium chloride and 50 mM sodium phosphate at pH 7.4. Squid were considered part of the same clutch if they hatched from eggs laid by the same parental pair at the same time, and the hatchlings emerged synchronously. Clutch identity was tracked in downstream analyses to account for any genetic background effects.

### RNA extraction, sequencing, alignment, and counting

Tissues of interest (skin at 15 min, 1 h, and 3 h; light organ at 1 h) were dissected from squid and fixed in RNALater (Thermo Fisher).

For skin, RNA was extracted using the Qiagen RNeasy Mini Kit with QIAshredder columns (Qiagen) per manufacturer’s instructions. Samples were treated with TURBO DNase (Thermo Fisher) to remove DNA contamination. RNA integrity was assessed using RNA 6000 Pico Kit for Bioanalyzer (Agilent Technologies). mRNA was separated from total RNA using NEBNext Poly(A) mRNA Magnetic Isolation Module (New England Biosciences), and RNA-seq libraries were constructed using the NEBNext Ultra II RNA Library Prep Kit for Ilumina following the manufacturer’s protocols. The libraries were sequenced as paired-end reads (2 × 100 bp) on an Illumina NextSeq2000 at the Millard and Muriel Jacobs Genetics and Genomics Laboratory at Caltech.

For light organs at 1 h, tissues were digested with Proteinase K (New England Biolabs) in Proteinase K Buffer (20 mM Tris-HCl, pH 7.5, 10 mM EDTA, 10 mM EGTA, 100 mM sodium chloride, 0.5% Triton X-100, and 0.2% sodium dodecyl sulfate), then RNA was extracted with the Qiagen RNeasy Mini Kit (*35*). Samples were treated with TURBO DNase (Thermo Fisher) to remove DNA contamination. RNA was fragmented with 1x Fast AP buffer (Thermo Fisher) at 91°C for 3 min then dephosphorylated with Fast AP and T4 PNK (New England Biolabs). RNA was cleaned with Zymo RNA Clean & Concentrator 5 (Zymo Research) then ligated to a RiL19 adaptor as previously described (*36*). Reverse transcription was performed using Template Switching RT Enzyme Mix (New England Biolabs) per the manufacturer’s instructions using an AR17 primer (ACACGACGCTCTTCCGA) and 3TR3 template switching oligo (CAGACGTGTGCTCTTCCGATCTrGrGrG), both produced by Integrated DNA Technologies.

In both cases, reads were aligned to the *E. scolopes* reference genome (v2.2) using STAR (v2.7.10b) in two-pass mode with a read overhang of 99. featureCounts (v2.0.1) was used to get gene counts using the -t exon (*37*).

### Differential expression analysis

DE analysis was done in R with DESeq2 (*38*). Each time point (15 min, 1 h, 3 h) was analyzed separately with clutch included as a covariate (design = ∼ clutch + condition), where condition indicated exposure to *V. fischeri* or not. For each time point, DE was assessed using DESeq2 via the results function using all default parameters. P-values were adjusted within each timepoint. Genes were called as differentially expressed within a given time point if padj < 0.05 or padj < 0.1 (see figure legends) and |log2FoldChange| > 0.5. Because the 3 h RNA-seq came from different parental pairs then 15 min and 1 h samples, log_2_ fold change was used for comparisons across time. PCA plots were created using cleartools, and alluvial plots with wompwomp (*39, 40*).

### Modeling the number of bacteria on the skin

#### General assumptions

In all models, bacteria were assumed to be randomly distributed throughout seawater as a spatial Poisson process with constant density. V. fischeri was assumed to be present at a concentration of 1000 CFU/mL, corresponding to approximately 1 bacterial cell/mm³. Juvenile squid were approximated as spheres with a diameter of 1 mm (radius r = 0.5 mm). This yielded a cross-sectional area of: A = πr² = 0.785 mm² and a total external surface area of: S = 4πr² = 3.14 mm². All models assumed homogeneous bacterial distributions, independent bacterial encounters, constant parameter values over time, and no depletion or clustering of bacteria near the squid surface. These models are intended as simplified first-order estimates of bacterial exposure and interaction dynamics.

#### Surface flux model

In the surface flux model, bacterial encounters were modeled as a Poisson process based on bacterial arrival onto the squid surface: N_A(t) ∼ Poisson(j_A S t) where j_A represents the arrival flux of species A onto the squid surface (cells/mm²/min), S is the squid surface area, and t is time in minutes. For the calculations shown, j_A was set to 2.5 cells/mm²/min.

#### Volume sampling model

In the volume sampling model, the squid was assumed to move through seawater at constant velocity v, thereby sampling fresh water volume over time. The sampled water volume per minute was estimated as: Q = πr²v where Q is the volume of seawater sampled per minute. Bacterial encounters were then modeled as: N_A(t) ∼ Poisson(c_A Q t) where c_A is the bacterial concentration. Using c_A = 1 cell/mm³ and v = 10 mm/min yielded: N_A(t) ∼ Poisson(0.785vt).

#### Random walk model

To account for non-linear squid movement, squid motion was alternatively modeled as a three-dimensional random walk using a Wiener process (Brownian motion). The effective explored volume was estimated using the Wiener sausage approximation: V_eff(t) ≈ (4/3)πr³ + 4πrDt where D is the effective motility diffusion coefficient (mm²/min). Encounters were modeled as: N_A(t) ∼ Poisson(c_A V_eff(t)) using D = 0.1 mm²/min.

#### Hybrid encounter and adhesion model

To model selective attachment, a hybrid encounter model was used in which bacterial arrivals were first determined by the volume sampling framework and then filtered by an adhesion probability p_adh,A. This produced a thinned Poisson process: N_attach,A(t) ∼ Poisson(c_A Q p_adh,A t) where p_adh,A represents the probability that an encountered bacterium successfully adheres to the squid surface. For the calculations shown, v = 10 mm/min and p_adh,A = 0.01.

### Hybridization chain reaction fluorescence *in situ* hybridization (HCR)

#### RNA labeling

HCR probes were designed using *in situ* probe generator (*41*). HCR was performed as previously described (*42, 43*). Briefly, samples were fixed with 4% paraformaldehyde (PFA) in marine PBS (mPBS) overnight. Fixed samples were permeabilized overnight in 1% Triton X-100 in mPBS. Samples were then pre-hybridized in HCR hybridization buffer (Molecular Technologies) for 30 min at 37 °C with gentle agitation. Hybridization was performed overnight at 37 °C with 500 µl 4 nM probe stock in HCR hybridization buffer (Molecular Technologies) per sample. Following hybridization, excess probes were removed by washing at 37 °C with HCR wash buffer (Molecular Technologies), then at room temperature (*1*) with 5X saline-sodium citrate and 0.1% Tween 20 (5X SSCT, Invitrogen). Samples were then pre-incubated in amplification buffer (Molecular Technologies) at room temperature (RT). Then, 2 µl of a 3 µM solution of hairpins (Molecular Technologies) were heated to 95 °C, cooled to RT, and added to 100 µl of amplification solution. Amplification was carried out overnight at RT with gentle agitation. Excess hairpins were removed by washing in 5xXSSCT buffer. Samples were counterstained overnight with a solution of 1:100 DAPI and 1:10,000 CellMask Orange Plasma Membrane Stain (Invitrogen) in mPBS prior to imaging.

#### Imaging and analysis

Imaging was performed on a Zeiss LSM900 confocal microscope. For mucin-like and chitin-binding protein, tiling was performed to collect ∼30 ovate cells expressing these genes. Ciliary cells were manually segmented and mean fluorescence intensity quantified in FIJI (*44*). For quantitative LLTP analysis, 5-10 ciliary cells were imaged for each skin sample using a 40x oil objective with 3.5x optical magnification. 35 optimal width optical sections were taken for each cell. Images were quantified with a custom Python script. Briefly, the HCR channel was flattened with a maximum z-projection and brightness adjusted. Small elements were identified using the top-hat transform with a 10 px disk structuring element. The resulting image was binarized using Otsu’s Method, and objects were labeled with scikit-image’s measure.label function. Large (>1200 px2) and small (< 4 px2) objects were removed, and object counts were converted to objects/µm2 using dimensions extracted from the image metadata. Image analysis script was written with the assistance of Claude Sonnet 5.5. Additional imaging details are available in Table S1.

#### Live imaging

Hatchling squid were anesthetized in offshore seawater containing 2% ethanol and CellMask Orange Plasma Membrane Stain (Invitrogen) at a 1:10,000 dilution. Anesthetized animals were immobilized under a glass coverslip in a 60 mm dish containing 5 mL anesthetic solution and viewed on a Zeiss LSM900 upright confocal microscope with a 40x water objective and 3x optical magnification. Bacteria grown to an OD_600_ of ∼0.8 in SWT media were added dropwise to a final concentration of ∼100,000 CFUs/mL. Single z-planes were collected in GFP and CellMask Orange channels with the pinhole set to 1.3 Airy units on the CellMask channel to increase optical section size. Videos were collected using a maximum scan speed for between 10 and 30 sec. After imaging, squid were euthanized with 4% ethanol in offshore seawater. Additional imaging details are available in Table S1.

## Acknowledgments

We acknowledge helpful comments on the project from all members of the Pachter, McFall-Ngai, and Ruby laboratories. Computational resources were provided by the Caltech Resnick High Performance Computing Center. Sequencing was performed at the Caltech Millard and Muriel Jacobs Genetics and Genomics Laboratory, as well as in the laboratory of Dr. Mitchell Guttman at Caltech.

## Author contributions

Conceptualization: VB, DDH, MJM

Methodology: VB, DDH

Investigation: VB, DDH, ACH, NR, BJ

Visualization: VB, DDH, ACH

Funding acquisition: MJM, EGR

Project administration: MJM

Supervision: MJM, EGR, LP

Writing – original draft: VB, DDH

Writing – review & editing: VB, DDH, EGR, MJM

## Data, code, and materials availability

All data, code, and materials used in the analyses will be made available before publication.

## Supplementary Materials

**Fig. S1.**
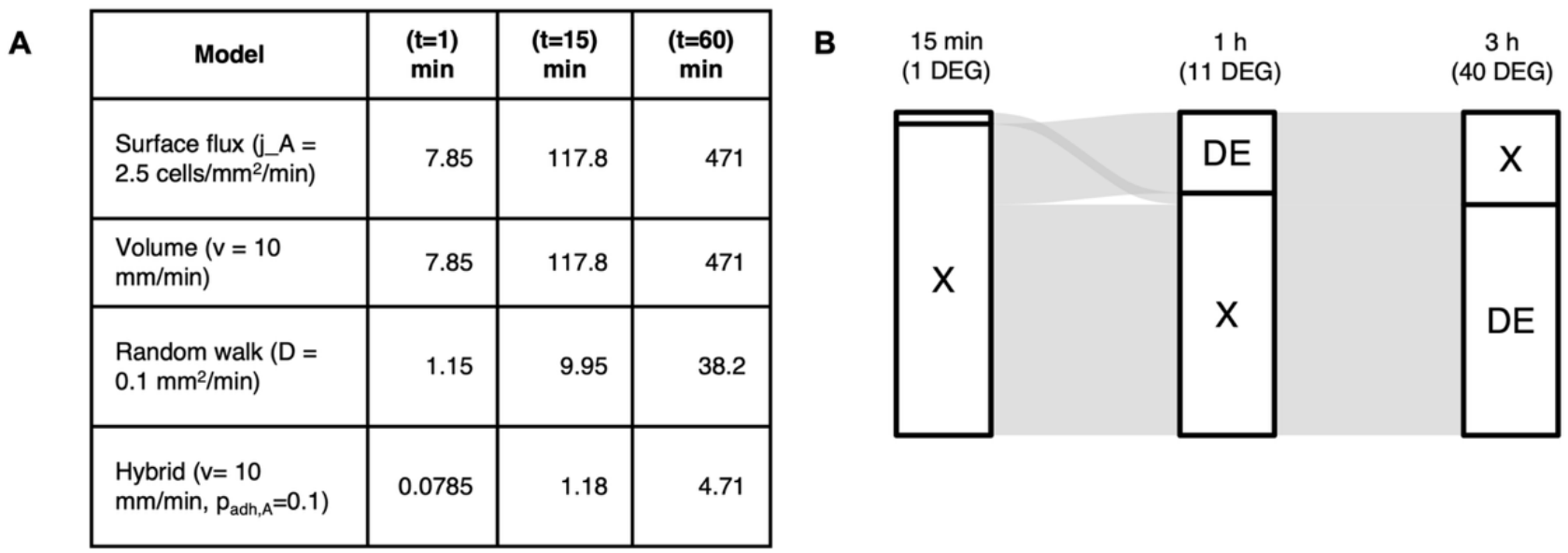
(**A)** Physical models of bacterial interactions with squid skin. Values indicate estimated bacteria contacts with skin at each timepoint. (**B**) Alluvial plot of differentially expressed genes across three timepoints. Significantly differentially expressed genes (adjusted p ≤ 0.1, |log_2_FC| ≥ 0.5) rose from one at 15 min to 11 at 1 h, to 40 at 3 h. DE = differentially expressed, X = not expressed at that timepoint.

**Fig. S2.**
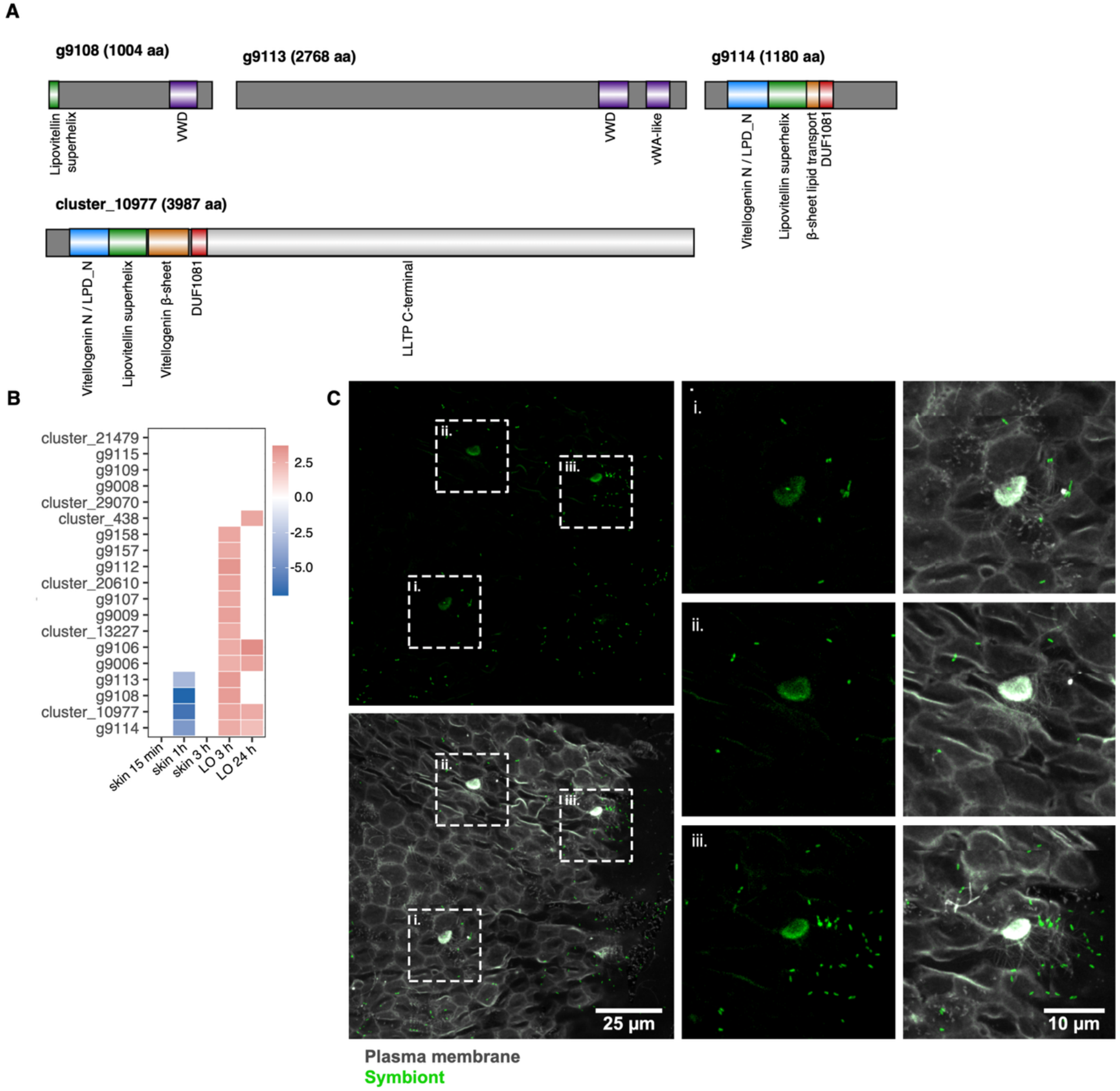
(A) Models of LLTP proteins with domains predicted by InterPro. (**B**) LLTP expression in skin and light organ, showing that symbiosis-dependent LLTP expression trends are opposite in the two tissues. (**C**) *V. fischeri* (green) clustered around ciliary tuft cells on the skin (CellMask Orange, gray).

**Table S1.**
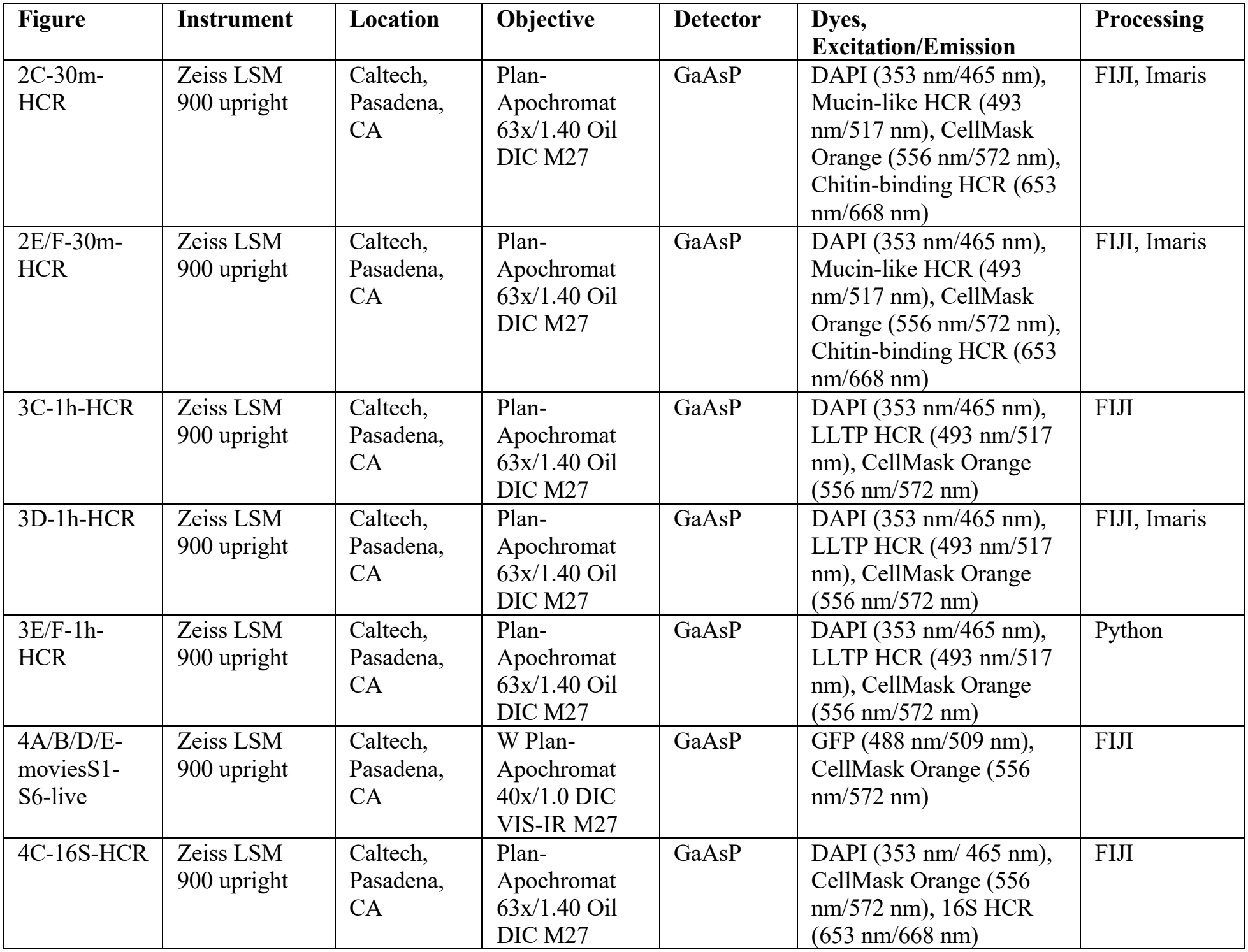
Imaging characteristics.

**Movie S1.**

Live imaging of GFP-labeled *V. fischeri* (conventional laboratory strain ES114) associated with ciliary tuft cells of hatchling squid. Green, *V. fischeri*; orange, plasma membrane (CellMask Orange).

**Movie S2.**

Live imaging of GFP-labeled *V. fischeri* (conventional laboratory strain ES114) associated with ciliary tuft cells of hatchling squid. Green, *V. fischeri*; orange, plasma membrane (CellMask Orange).

**Movie S3.**

Live imaging of GFP-labeled *V. fischeri* (dominant strain MB13B2) associated with ciliary tuft cells of hatchling squid. Green, *V. fischeri*; orange, plasma membrane (CellMask Orange).

**Movie S4.**

Live imaging of GFP-labeled *V. fischeri* (dominant strain MB13B2) associated with ciliary tuft cells of hatchling squid. Green, *V. fischeri*; orange, plasma membrane (CellMask Orange).

**Movie S5.**

Live imaging of the skin of squid colonized for 24 h with GFP-labeled *V. fischeri* (conventional strain ES114). Green, *V. fischeri*; orange, plasma membrane (CellMask Orange). No bacteria were visible associated with ciliary cells.

**Movie S6.**

Live imaging of the skin of squid colonized for 24 h with GFP-labeled *V. fischeri* (conventional strain ES114). Green, *V. fischeri*; orange, plasma membrane (CellMask Orange).). No bacteria were visible associated with ciliary cells.

**Data S1.**

Tabulated RNA-seq data for genes in the gradually induced, repressed, and late response clusters in the skin shown in Fig. 1D.

**Data S2.** Tabulated RNA-seq data for differentially expressed genes in the light organ at 1 h post-exposure, as shown in Fig. 1F.

**Data S3.**

Tabulated data for genes shown in the heatmap Fig. 2A.

## REFERENCES

1. K. Clayton, A. F. Vallejo, J. Davies, S. Sirvent, M. E. Polak, Langerhans cells—programmed by the epidermis. Frontiers in Immunology 8, (2017).

2. S. Naik, N. Bouladoux, J. L. Linehan, S.-J. Han, O. J. Harrison, C. Wilhelm, S. Conlan, S. Himmelfarb, A. L. Byrd, C. Deming, M. Quinones, J. M. Brenchley, H. H. Kong, R. Tussiwand, K. M. Murphy, M. Merad, J. A. Segre, Y. Belkaid, Commensal–dendritic-cell interaction specifies a unique protective skin immune signature. Nature 520, (2015).

3. J. Oh, A. Y. Voigt, The human skin microbiome: from metagenomes to therapeutics. Nature Reviews Microbiology 23, (2025).

4. S. V. Nyholm, M. J. McFall-Ngai, A lasting symbiosis: how the Hawaiian bobtail squid finds and keeps its bioluminescent bacterial partner. Nature Reviews Microbiology 19, (2021).

5. B. W. Jones, M. K. Nishiguchi, Counterillumination in the Hawaiian bobtail squid, *Euprymna scolopes* Berry (Mollusca: Cephalopoda). Marine Biology 144, (2004).

6. S. V. Nyholm, E. V. Stabb, E. G. Ruby, M. J. McFall-Ngai, Establishment of an animal–bacterial association: recruiting symbiotic vibrios from the environment. Proceedings of the National Academy of Sciences 97, (2000).

7. K. A. Gundlach, J. Nawroth, E. Kanso, F. Nasrin, E. G. Ruby, M. J. McFall-Ngai, Ciliated epithelia are key elements in the recruitment of bacterial partners in the squid-vibrio symbiosis. Frontiers in Cell and Developmental Biology 10, (2022).

8. S. V. Nyholm, B. Deplancke, H. R. Gaskins, M. A. Apicella, M. J. McFall-Ngai, Roles of *Vibrio fischeri* and nonsymbiotic bacteria in the dynamics of mucus secretion during symbiont colonization of the *Euprymna scolopes* light organ. Applied and Environmental Microbiology 68, (2002).

9. T. A. Koropatnick, J. R. Kimbell, M. J. McFall-Ngai, Responses of host hemocytes during the initiation of the squid-vibrio symbiosis. The Biological Bulletin 212, (2007).

10. F. Chen, B. C. Krasity, S. M. Peyer, S. Koehler, E. G. Ruby, X. Zhang, M. J. McFall-Ngai, Bactericidal permeability-increasing proteins shape host-microbe interactions. mBio 8, (2017).

11. A. G. Department of the Environment (DoE), “2016 SoE Marine Chapter - State and Trends - Marine microbial community composition,” (2016).

12. E. Vinogradov, C. Wilde, E. M. Anderson, A. Nakhamchik, J. S. Lam, D. A. Rowe-Magnus, Structure of the lipopolysaccharide core of *Vibrio vulnificus* type strain 27562. Carbohydrate Research 344, (2009).

13. N. Kremer, J. Schwartzman, R. Augustin, L. Zhou, E. G. Ruby, S. Hourdez, M. J. McFall-Ngai, The dual nature of haemocyanin in the establishment and persistence of the squid–vibrio symbiosis. Proceedings of the Royal Society B: Biological Sciences 281, (2014 Jun 22).

14. N. Kremer, E. E. R. Philipp, M.-C. Carpentier, C. A. Brennan, L. Kraemer, M. A. Altura, R. Augustin, R. Häsler, E. A. C. Heath-Heckman, S. M. Peyer, J. Schwartzman, B. A. Rader, E. G. Ruby, P. Rosenstiel, M. J. McFall-Ngai, Initial symbiont contact orchestrates host-organ-wide transcriptional changes that prime tissue colonization. Cell Host & Microbe 14, (2013).

15. J. von Byern, N. Cyran, W. Klepal, M. T. Nödl, L. Klinger, Characterization of the adhesive dermal secretion of *Euprymna scolopes* Berry, 1913 (Cephalopoda). Zoology 120, (2017).

16. V. C. Amador, C. A. d. Santos-Silva, L. M. B. Vilela, M. Oliveira-Lima, M. de Santana Rêgo, R. S. Roldan-Filho, R. L. d. Oliveira-Silva, A. B. Lemos, W. D. de Oliveira, J. R. C. Ferreira-Neto, S. Crovella, A. M. Benko-Iseppon, Lipid transfer proteins (LTPs)—Structure, diversity and roles beyond antimicrobial activity. Antibiotics 10, (2021).

17. C. Bongrand, E. G. Ruby, The impact of *Vibrio fischeri* strain variation on host colonization. Current Opinion in Microbiology 50, (2019).

18. M. G. Haygood, B. M. Tebo, K. H. Nealson, Luminous bacteria of a monocentrid fish (*Monocentris japonicus*) and two anomalopid fishes (*Photoblepharon palpebratus* and *Kryptophanaron alfredi*): population sizes and growth within the light organs, and rates of release into the seawater. Marine Biology 78, (1984).

19. S. Koehler, R. Gaedeke, C. Thompson, C. Bongrand, K. L. Visick, E. G. Ruby, M. J. McFall-Ngai, The model squid-vibrio symbiosis provides a window into the impact of strain- and species-level differences during the initial stages of symbiont engagement. Environmental Microbiology 21, (2018).

20. M. S. Wollenberg, E. G. Ruby, Population structure of *Vibrio fischeri* within the light organs of *Euprymna scolopes* squid from Two Oahu (Hawaii) populations. Applied and Environmental Microbiology 75, (2009).

21. S. Shibata, E. S. Yip, K. P. Quirke, J. M. Ondrey, K. L. Visick, Roles of the structural symbiosis polysaccharide (*syp*) genes in host colonization, biofilm formation, and polysaccharide biosynthesis in *Vibrio fischeri*. Journal of Bacteriology, (2012).

22. D. M. B. Post, L. Yu, B. C. Krasity, B. Choudhury, M. J. Mandel, C. A. Brennan, E. G. Ruby, M. J. Mcfall-Ngai, B. W. Gibson, M. A. Apicella, O-antigen and core carbohydrate of *Vibrio fischeri* lipopolysaccharide: composition and analysis of their role in *Euprymna scolopes* light organ colonization. Journal of Biological Chemistry 287, (2012).

23. A. B. Walker, E. V. X. Widun, E. A. C. Heath-Heckman, The neuroanatomy of the Hawaiian bobtail squid juvenile bacterial light organ. BMC Biology, (2026).

24. L. R. Dwyer, T. C. Scharschmidt, Early life host-microbe interactions in skin. Cell Host & Microbe 30, (2022/05/11).

25. J. M. Leech, M. O. Dhariwala, M. M. Lowe, K. Chu, G. R. Merana, C. Cornuot, A. Weckel, J. M. Ma, E. G. Leitner, J. R. Gonzalez, K. S. Vasquez, B. A. Diep, T. C. Scharschmidt, Toxin-triggered interleukin-1 receptor signaling enables early-life discrimination of pathogenic versus commensal skin bacteria. Cell Host & Microbe 26, (2019/12/11).

26. Y. Zhao, C. Yu, J. Zhang, Q. Yao, X. Zhu, L. Zhou, The gut-skin axis: emerging insights in understanding and treating skin diseases through gut microbiome modulation. International Journal of Molecular Medicine 56, (2025 Sep 29).

27. N. C. Wilcox, G. Taheri, K. Halievski, S. Talbot, J. R. Silva, N. Ghasemlou, Interactions between skin-resident dendritic and Langerhans cells and pain-sensing neurons. Journal of Allergy and Clinical Immunology 154, (2024).

28. M. Bright, S. Bulgheresi, A complex journey: transmission of microbial symbionts. Nature Reviews Microbiology 8, (2010 Mar).

29. D. B. Holland, R. A. Bojar, M. D. Farrar, K. T. Holland, Differential innate immune responses of a living skin equivalent model colonized by *Staphylococcus epidermidis* or *Staphylococcus aureus*. FEMS Microbiology Letters 290, (2009/01/01).

30. M. G. Dominguez-Bello, E. K. Costello, M. Contreras, M. Magris, G. Hidalgo, N. Fierer, R. Knight, Delivery mode shapes the acquisition and structure of the initial microbiota across multiple body habitats in newborns. Proceedings of the National Academy of Sciences of the United States of America 107, (2010 Jun 21).

31. A. C. Hargadon, J. W. Viliunas, S. Koehler, A. B. Thies, G. Y. Chen, M. S. Ladinsky, J. Kuwabara, V. Avila-Magana, E. G. Ruby, M. Tresguerres, M. J. McFall-Ngai, An acidic microenvironment produced by the V-type ATPase of *Euprymna scolopes* promotes specificity during *Vibrio fischeri* recruitment. Communications Biology 7, (2024).

32. J. Graf, P. V. Dunlap, E. G. Ruby, Effect of transposon-induced motility mutations on colonization of the host light organ by *Vibrio fischeri*. Journal of Bacteriology 176, (1994).

33. E. V. Stabb, K. A. Reich, E. G. Ruby, *Vibrio fischeri* genes *hvnA* and *hvnB* encode secreted NAD(+)-glycohydrolases. Journal of Bacteriology 183, (2001).

34. K. J. Boettcher, E. G. Ruby, Depressed light emission by symbiotic *Vibrio fischeri* of the sepiolid squid *Euprymna scolopes*. Journal of Bacteriology 172, (1990).

35. S. A. Quinodoz, P. Bhat, P. Chovanec, J. W. Jachowicz, N. Ollikainen, E. Detmar, E. Soehalim, M. Guttman, SPRITE: a genome-wide method for mapping higher-order 3D interactions in the nucleus using combinatorial split-and-pool barcoding. Nature Protocols 17, (2022).

36. J. M. Engreitz, A. Pandya-Jones, P. McDonel, A. Shishkin, K. Sirokman, C. Surka, S. Kadri, J. Xing, A. Goren, E. S. Lander, K. Plath, M. Guttman, The Xist lncRNA exploits three-dimensional genome architecture to spread across the X chromosome. Science 341, (2013).

37. Y. Liao, G. K. Smyth, W. Shi, featureCounts: an efficient general purpose program for assigning sequence reads to genomic features. Bioinformatics 30, (2014).

38. M. I. Love, W. Huber, S. Anders, Moderated estimation of fold change and dispersion for RNA-seq data with DESeq2. Genome Biology 15, (2014).

39. L. Pachter. (https://cleartools.github.io/scclrR/}, 2026).

40. J. Rich, C. Oakes, L. Pachter, Optimizing alluvial plots. (2025/09/03).

41. E. Kuehn, D. S. Clausen, R. W. Null, B. M. Metzger, A. D. Willis, B. D. Özpolat, Segment number threshold determines juvenile onset of germline cluster expansion in *Platynereis dumerilii*. Journal of Experimental Zoology Part B: Molecular and Developmental Evolution 338, (2022).

42. H. M. T. Choi, M. Schwarzkopf, M. E. Fornace, A. Acharya, G. Artavanis, J. Stegmaier, A. Cunha, N. A. Pierce, Third-generation *in situ* hybridization chain reaction: multiplexed, quantitative, sensitive, versatile, robust. Development 145, (2018).

43. K. Nikolakakis, E. M. Lehnert, M. J. McFall-Ngai, E. G. Ruby, Use of hybridization chain reaction-fluorescent *in situ* hybridization to track gene expression by both partners during initiation of symbiosis. Applied and Environmental Microbiology 81, (2015).

44. J. Schindelin, I. Arganda-Carreras, E. Frise, V. Kaynig, M. Longair, T. Pietzsch, S. Preibisch, C. Rueden, S. Saalfeld, B. Schmid, J.-Y. Tinevez, D. J. White, V. Hartenstein, K. Eliceiri, P. Tomancak, A. Cardona, Fiji: an open-source platform for biological-image analysis. Nature Methods 9, (2012).

